# Uterine cathepsin-mediated collagen clearance precedes parturition

**DOI:** 10.64898/2026.12.29.777385

**Authors:** Jacob Aronin, Monika Pandey, Bradley Isaacs, Christina Signoretti, Carlos O Lizama, Michael J. Podolsky

## Abstract

The uterus undergoes extensive extracellular matrix remodeling throughout pregnancy, including the accumulation of collagen which is then rapidly cleared during postpartum uterine involution. However, the molecular underpinnings of this process and their temporal regulation remain incompletely defined. Here we confirmed uterine collagen content increases progressively during pregnancy and declines sharply following parturition. However, we found that collagen fragments accumulate within uterine tissue and excreted urinary collagen increases prior to parturition, indicating that uterine collagen degradation actually precedes parturition. Uterine collagenolytic activity in the pre-parturition period is predominantly due to lysosomal enzymes, in particular CTSB. Together, these findings identify CTSB as a major effector of collagen clearance preceding parturition and establish that uterine collagen degradation at term begins earlier than previously known.

## Introduction

Collagen is the most abundant structural protein of the extracellular matrix (ECM) and is central to uterine function throughout pregnancy and parturition (1). During gestation the mammalian uterus undergoes growth driven by smooth muscle hypertrophy and extensive collagen deposition and crosslinking, which provide the tensile strength needed to accommodate the growing fetus (2). At term, this collagen-rich matrix must be rapidly remodeled: localized degradation of collagen facilitates cervical ripening and dilation, along with separation of the placenta and fetal membranes from the uterine wall and postpartum involution, during which the uterus returns to its non-pregnant state (3). Studies in both rodents and humans have shown that uterine collagen is degraded remarkably quickly after delivery, highlighting the postpartum uterus as one of the most striking examples of physiological ECM clearance (4).

While post-parturition uterine ECM degradation and pre-parturition cervical ECM turnover are well documented (5), the specific kinetics and effectors of peri-parturition uterine collagen clearance remain elusive. For example, studies that tracked collagen degradation by measuring urine hydroxyproline in cows and humans showed equivocal results in the pre-parturition period (6, 7). Here we sought to define the specific timing of peri-parturition uterine collagen turnover and uncover its key molecular regulators.

## Results

### Uterine collagenolytic activity is increased prior to parturition

We first measured total uterine collagen content across gestation and immediately following parturition by utilizing the hydroxyproline assay. Collagen content increased throughout pregnancy and then fell following parturition, consistent with prior studies in murine models and humans (2, 4, 8) (Fig. 1A). To understand the kinetics of collagen turnover we developed a non-invasive assay to detect type I collagen fragments in body fluids using an ELISA and then measured excreted urinary collagen throughout gestation and after parturition (Fig. 1B). As expected, urinary collagen was detectable and increased over baseline in the post-parturition period (Fig. 1B), corresponding to decreasing uterine hydroxyproline (Fig. 1A). In addition, though, we also found a significant increase in urinary collagen on the day immediately prior to parturition as compared with other timepoints throughout pregnancy (Fig. 1B). Furthermore, collagen hybridizing peptide (CHP) staining, which identifies collagen fragments, also increased in uterine tissue in the pre-parturition period (Fig. 1C), suggesting urinary collagens identified at the same timepoint could at least in part be coming from uterine collagen breakdown.

**Figure 1.**
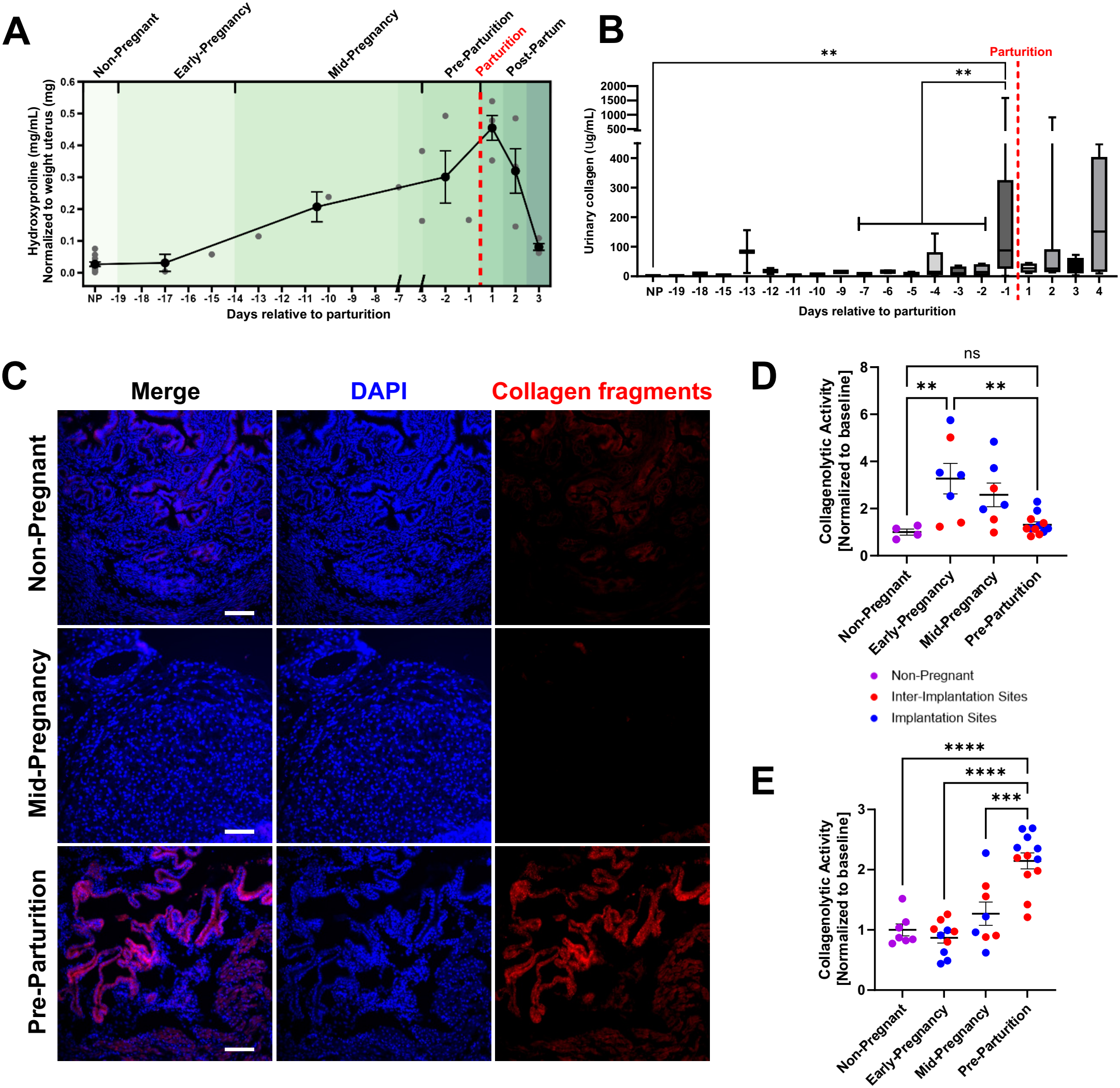
Collagenolytic activity in the uterus increases before parturition. (A) Hydroxyproline content of mouse uteri at baseline, during, and after gestation (N=3-16 per gestation group). (B) Collagen content of urine determined via ELISA on multiple mice during the peri-parturition period. Baseline = non-pregnant female. Statistics: Mann-Whitney U test (day −1 vs. either the prior week of pregnancy or vs. baseline); ** p < 0.01; N=4-8 per group for days −5 through +4 and NP; N=1-2 per day for days −19 to −6. (C) Collagen Hybridizing Peptide staining of collagen fragments in mouse uteri at baseline, mid-gestation, and pre-parturition (images representative of N=3-4 per gestation group; scale bar = 100 um). (D) Collagenolytic activity determined under neutral conditions utilizing the DQ collagen assay, performed on implantation site and inter-implantation site uterine lysates from pregnant mouse uteri throughout gestation (N=3-7 per gestation group; differences assessed using one-way ANOVA with post hoc Šidák testing; p<0.01**, p<0.001***). E) Collagenolytic activity determined under acidic and reducing conditions with the DQ collagen assay, performed on implantation site and inter-implantation site uterine lysates from pregnant mouse uteri throughout gestation (N=3-7 per gestation group; differences assessed using one-way ANOVA with post hoc Šidák testing; p<0.001***, p<0.0001****).

We then directly measured collagenolytic activity in uterine tissue throughout gestation using a dye-quenched (DQ) collagen assay (9) (Fig. 1D-E). Using standard assay conditions, we found uterine collagenolytic activity was elevated in early pregnancy (Fig. 1D), likely corresponding to known increase in Matrix Metalloprotease (MMP) activity during embryo implantation (10). However, under acidic and reducing assay conditions, which mimic the intra-lysosomal milieu, we found a robust increase in collagen degradation pre-parturition (Fig. 1E). We interpret these data to suggest that increased uterine collagenolysis in pre-parturition is likely due to lysosomal proteases.

### CTSB drives pre-parturition uterine collagenolytic activity

We performed bulk RNA sequencing of non-pregnant and post-partum uteri during timepoints corresponding to high collagen breakdown and analyzed gene expression of lysosomal proteases, primarily cathepsins due to their known collagenolytic activity (11) (Fig. 2A-B). Several cathepsins exhibit uterine expression at baseline and are already elevated in the earliest post-partum timepoint we assayed, in particular *Ctsb*, suggesting a possible role in pre-parturition collagenolysis. Therefore, we measured specific CTSB enzymatic activity in uterine lysates throughout pregnancy and found that CTSB activity increases close to parturition (Fig. 2C). This corresponded with an increase in CTSB protein abundance as measured by western blotting, both in implantation and inter-implantation sites (Fig. 2D-G) as well as by immunofluorescence imaging (Fig. 2H).

**Figure 2.**
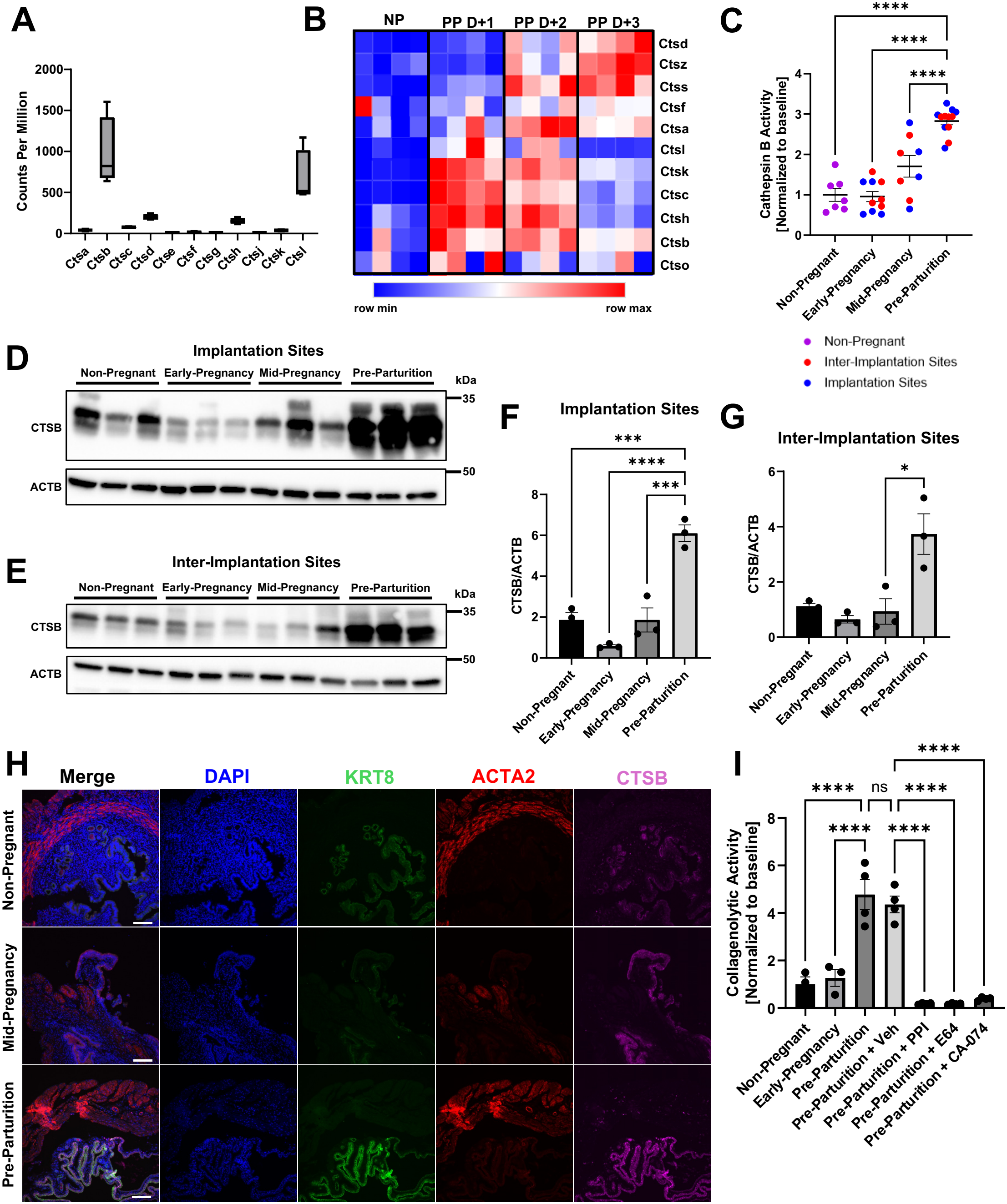
CTSB is a major contributor to collagenolytic activity in the pre-parturition uterus. (A) Baseline expression levels of selected cathepsins in non-pregnant whole mouse uterus via bulk tissue 3’Tagseq RNA sequencing; (N=4 per timepoint). (B) Heatmap of 3’Tagseq RNA sequencing data showing cathepsin expression in non-pregnant and post-partum mouse uteri at specified days (PP= post partum days 1, 2, and 3) (N=4 per timepoint). (C) Fluorescent CTSB activity assay of implantation site and inter-implantation sites in mouse uteri (N=3-7 per gestation group; differences assessed using one-way ANOVA with post hoc Šidák testing; p<0.05*, p<0.0001****). (D-G) Western blot of implantation sites (D) and inter-implantation sites (E) as indicated with corresponding densitometry for implantation sites (F) and inter-implantation sites (G) (N=3 per group; one-way ANOVA with post hoc Šidák if the ANOVA was significant, or Kruskal-Wallis test with post hoc Dunn’s multiple comparison; p<0.001***, p<0.0001****). (H) Immunofluorescence staining of mouse uteri for ACTA2 (myometrium), KRT8 (uterine epithelium), CTSB, and DAPI (N=representative of 3-4 per gestation group; scale bar = 100 um). (I) Acidic and reducing conditions DQ collagen assay of mouse uterine lysates harvested at timepoints indicated, incubated with no treatment, vehicle (Veh=DMSO), pan-protease inhibitor (PPI), general cysteine protease inhibitor (E64), or CTSB-specific inhibitor (CA-074) (N=3-4 per group; differences assessed using one-way ANOVA with post hoc Šidák testing; p<0.0001****).

Finally, to determine the contribution of CTSB to uterine collagenolytic activity pre-parturition we utilized pharmacologic inhibitors in the DQ assay (Fig. 2I). We found the increase in collagenolytic activity in the pre-parturition uterus appears to be almost wholly driven by CTSB, as a CTSB-specific inhibitor abrogated the activity to a similar level as a non-specific pan-protease inhibitor and a general cysteine protease inhibitor (Fig. 2I).

## Discussion

Here we show that in the mammalian uterus collagen degradation actually precedes parturition, rather than just follows it. These findings were facilitated by our novel collagen ELISA which we believe is more sensitive than previously published urine hydroxyproline assays (6, 7), Our data indicate that CTSB plays a major role in this process. Collagen degradation in the cervix during this period is well documented, including the activation of both extracellular and intracellular degradative pathways to trigger the breakdown of collagen crosslinks and induce cervical ripening (12). This ripening is what allows for cervical dilation as a key step in parturition. In this study we instead focused on collagen homeostasis in the uterus during this process since relatively less was understood about this tissue bed.

We observed increased collagen fragments in urine prior to parturition, increased collagen fragments in uterus, increased collagenolytic activity in uterine implantation and inter-implantation sites, and in particular increased acidic protease activity in the uterus driven predominantly by CTSB, along with coordinated upregulation of CTSB at the mRNA and protein levels. We hypothesize this CTSB-driven collagen degradation is required for parturition to proceed.

As above, our data suggest pre-parturition uterine collagen clearance is predominantly mediated by proteases active under acidic and reducing conditions, especially CTSB. While we observed that early in pregnancy neutral collagenolytic activity is elevated, consistent with previous studies indicating MMPs are central to blastocyst implantation (10), the importance of collagenolysis mediated by lysosomal enzymes at the end of pregnancy has been hypothesized (2) but remains understudied.

CTSB has relatively weak activity against mature, heavily crosslinked collagens but can degrade collagen fragments or less mature collagens (13). Our interpretation is that a large surge in CTSB is produced just before parturition to facilitate fetal membrane and placental separation and expulsion. Additional work will be needed to validate the *in vivo* essentiality of cathepsin-mediated collagenolysis for parturition. Furthermore, we cannot rule out that other cathepsins are also contributing to this process – in fact, it is likely that other cathepsins do play a role given the expected redundancy and the gene expression patterns of other cathepsins we identified in the post-parturition period. Lastly, future directions will also include translating these findings across other mammalian species including humans.

## Materials and Methods

All study data and material and methods are included in the article and SI appendix.

## Acknowledgments

This work was funded by Weill Cornell Medicine.

