## Supplement for "Uterine cathepsin-mediated collagen clearance precedes parturition"

### Materials and Methods

Uterus sample collection: All animal experiments were approved by the Weill Cornell Medicine Institutional Animal Care and Use Committee. Wild-type C57BL/6 female mice (6-12 weeks old) were housed overnight with males and checked in the morning for vaginal plugs to obtain accurately timed pregnant mice. The day of plug formation was counted as gestational day 0 (GD0), while birth occurred in the early morning hours of GD19-20. We also weighed the mice and confirmed the gestational age by measuring the crown-rump length of the fetus and fetal developmental stage (1). Animals were anesthetized with isoflurane and then euthanized. Uteri were collected from nonpregnant and pregnant mice at various stages of pregnancy (early [GD1-5], mid [GD7-13], and pre-parturition [GD17-19]). Fetuses and placenta were removed from uteruses before processing (2).

Uterus Preparation: Uterus tissue was prepared for downstream analysis in two ways: fixation for histology and homogenization for enzymatic activity and protein concentration assessment. Samples prepared for fixation were fixed in 4% paraformaldehyde/phosphate-buffered solution (PBS) for 24 hours before being washed in PBS and embedded in either paraffin or OCT. Samples prepared for protein concentration and enzymatic activity assessment were homogenized with cold lysis buffer (Pierce IP Lysis buffer: Thermo Scientific Cat#87787). Lysates were made by freezing at –80C and thawing on ice three times followed by clarifying by centrifugation at 12,000g for 15 minutes and collecting supernatants.

Urinary Collagen ELISA: We designed a direct enzyme-linked immunosorbent assay to assess the total type 1 collagen. Urine was added to a high binding 96-well plate (Corning Ref#9018) and incubated overnight with bicarbonate/carbonate coating buffer (100mM $Na2CO3$ and $NaHCO3$ in distilled water, pH 9.6) at 4C. Samples were then washed with PBS before blocking in 2% BSA/PBA for an hour at RT with gentle shaking, washed again, and then incubated overnight with collagen 1 antibody (Goat anti-type I Collagen; Southern Biotech Cat #1310-01) with gentle shaking at 4C. The following day samples were washed before being incubated with secondary HRP-linked antibody (mouse anti-goat IgG-HRP; Santa Cruz Biotechnology Cat# sc-2354) at room temperature with gentle shaking for 70 minutes. The plate was then washed a final time before incubating with TMB substrate solution (1X TMB SUBSTRATE SOLUTION; Invitrogen ref# 00-4201-56) for 30 minutes and then stopped with 1M HCl. Absorbance was then quantified at 450nm on an Agilent Biotek Synergy H1multimode reader using associated Gen5 version 3.02 software. Urine was collected intermittently throughout this period from 10 mice across one to five pregnancies, which varied between mice.

Hydroxyproline Assay: A segment of uterus was dissected, homogenized, precipitated with trichloroacetic acid, and baked overnight at 110°C in concentrated HCl (12N) to yield total dry hydrolyzed protein. Total hydrolyzed protein samples were then vigorously resuspended in pure water via an orbital shaker for 2 hours. Chloramine-T (0.06 M) was added and samples were incubated at room temperature for 20 minutes; Ehrlich’s solution (30% perchloric acid and 4-(Dimethylamino)benzaldehyde (1 M) in 2-propanol) was added and samples were incubated for 15 minutes at 65°C. Hydroxyproline content was then spectrophotometrically quantified by measuring sample absorbance at 550 nm on an Agilent Biotek Synergy H1multimode reader using associated Gen5 version 3.02 software. This was compared relative to standards produced from solutions of known hydroxyproline (MilliporeSigma) concentration. Data was normalized to total uterus mass and assayed segment mass, then grouped by pregnancy stage (NP, early, mid, late, parturition, Post-Partum Days 1-3). Mean ± SEM is displayed for each stage.

Immunoblot: Uterine protein lysate samples (15-25 ug protein) were loaded into Bio-Rad Mini-PROTEAN 4-20% gradient precast gels and transferred to PVDF membranes (Bio-Rad and Millipore Immobilon). The membranes were blocked for 30 minutes in 5% BSA/PBS and incubated with primary antibodies against CTSB 1:1000 (Cell Signaling Cat#31718S), ACTB 1:4000 (Cell Signaling Cat#4970S), overnight at 4˚C. Membranes were then incubated with horseradish peroxidase-conjugated secondary antibodies 1:4000 (anti-Rabbit IgG Cell Signaling cat#7074S) and imaged with chemiluminescence ECL substrate (ECL Prime Western Blotting Detection Reagents; Cytiva cat# RPN2232) using ChemiDoc XRS+ (Bio-Rad; Image Lab 5.0). Associated densitometry was performed using ImageJ 1.54t (NIH), including normalization of CTSB to loading control ACTB.

DQ Collagen Assays: Collagenolytic activity was assessed by incubating uterus lysate homogenized with cold lysis buffer (Pierce IP Lysis buffer: Thermo Scientific ref#87787)) equivalent to 15 ug of protein with 12.5-25 ug/ml fluorescent DQ collagen substrate (Invitrogen, cat# D12060) at 37˚C in neutral buffer (0.05 M Tris-HCl, 0.15 M NaCl, and 5 mM $CaCl_2$; 5 uM $ZnCl_2$ pH 7.6). For the assay under neutral conditions, $ZnCl_2$ was added in order to counteract the EDTA present in the lysis buffer and allow for MMP activity (3)). Under acidic and reducing conditions, the following buffer was used to mimic intra-lysosomal conditions: 35 mM sodium acetate, 5 mM DTT, and 1mM EDTA pH 4.5 (4). Fluorescence was quantified via spectrofluorometer after 24 hours incubation at 37˚C at absorption and emission maxima of 485 nm and 538 nm, respectively, on an Agilent Biotek Synergy H1multimode reader using associated Gen5 version 3.02 software. Acidic assays were first neutralized with 5-5.5% by volume neutralization buffer (1 M Tris pH 10.4) before fluorescence was quantified after 24 hours. Mean fluorescence intensity is shown in which each data point displayed represents the mean of 2 technical replicates for an individual mouse normalized to the mean of the non-pregnant population.

Cathepsin Activity Assays: CTSB activity was assessed by incubating 15 ug of uterine lysate protein with CTSB-specific fluorogenic substrate (Z-Arg-Arg-AMC; EMD Millipore ref# 219392) in an acidic and reducing buffer (described above). Fluorescence was then quantified via spectrofluorometer after 1 hour at absorption and emission maxima (Excitation-370nm Emission-445nm) on an Agilent Biotek Synergy H1multimode reader using associated Gen5 version 3.02 software. Mean fluorescence intensity is shown in which each data point displayed represents the mean of 2 technical replicates for an individual mouse normalized to the mean of the non-pregnant population.

Inhibitor Assays: DQ Collagen and Cathepsin Activity assays were repeated as described above with either vehicle (DMSO) or the addition of 1% pan-protease inhibitor (Halt Protease & Phosphatase Inhibitor Cocktail, Thermo Scientific ref# 78442), cysteine protease inhibitor E64

(10uM; Cayman Chemical item# 10007963), or CTSB inhibitor CA-074 methyl ester (15uM; Targetmol cat# T3420).

Histology and Immunofluorescence: For histology, uterus was immersed in 4% PFA overnight at 4˚ C. CHP (3Helix) staining was done on 10um sections of frozen OCT blocks which were cut using a cryostat CM180 (Leica) and were attached to Superfrost Plus microscope slides (Fischer). Sections were incubated overnight with 20um R-CHP per manufacturer’s instructions. For immunofluorescence, uterus tissues were fixed in 4% PFA and 5-6um paraffin-embedded sections were stained with the following antibodies: anti-ACTA2-Cy3 (Invitrogen Catalog # 41-9760-82), anti-KRT8 (DSHB, ID: AB_531826), anti-CTSB (Cell Signaling Technology D1C7Y), followed by staining with secondary antibody conjugated to Alexa Fluor 488 or 647 and concurrent nuclear counter-staining with DAPI (4′,6-diamidino-2-phenylindole). Imaging was performed using a Nikon Eclipse microscope (×20 objective) with the NIS-Elements software. All images were brightness and contrast adjusted consistently using ImageJ/FIJI software.

RNA sequencing: RNA sequencing was performed with non-pregnant mice (n=4) and mice after post-partum day 1,2,3 (n=4). Total RNA from uterus was isolated using Qiagen RNeasy plus mini kit. Gene expression profiling of these primary uterus RNA samples were carried out using a 3′-tag-RNASeq protocol at the DNA Technologies and Expression Analysis Core Facility at University of California, Davis. Barcoded sequencing libraries were prepared using the QuantSeq FWD kit (Lexogen, Vienna, Austria) for multiplexed sequencing according to the recommendations of the manufacturer using the UDI-adapter and UMI Second-Strand Synthesis modules (Lexogen). High integrity total RNA samples were processed according to the QuantSeq default protocol. The fragment size distribution of the libraries was verified via micro-capillary gel electrophoresis on a LabChip GX system (PerkinElmer, Waltham, MA). The libraries were quantified by fluorometry on a Qubit fluorometer (LifeTechnologies, Carlsbad, CA), and pooled in equimolar ratios. The library pool was Exonuclease VII (NEB, Ipswich, MA) treated, SPRI-bead purified with KapaPure beads (Kapa Biosystems/Roche, Basel, Switzerland), quantified via qPCR with a Kapa Library Quant kit (Kapa Biosystems) on a QuantStudio 5 RT-PCR system (Applied Biosystems, Foster City, CA). Up to 48 libraries were sequenced per lane on a HiSeq 4000 sequencer (Illumina, San Diego, CA) with single-end 100 bp reads. FASTQ files were trimmed with Trimmomatic v0.38.1 (https://github.com/usadellab/Trimmomatic) and umi-tools (https://github.com/CGATOxford/UMI-tools) in order to remove low quality reads and any adapter contamination. The reads were mapped with MORPHEUS to the mouse genome (mm10/GRCm38). After mapping, all BAM files were used as input for HTSeq-count v0.91 to calculate transcript coverage. Data are to be deposited in the NCBI Gene Expression Omnibus (GEO) database under Accession no. PENDING). Heatmaps were built with Morpheus software (MIT).

Statistical analysis: Statistical analyses and graphs were generated using GraphPad Prism software version 10.6.0 (GraphPad Software, Inc, La Jolla, CA). All experiments (i.e. assays) were done in duplicate (technical replicates) to ensure reproducibility of single values. Normality (Shapiro Wilk) and outlier [Robust Regression and Outlier Removal; Q=1%] tests were performed. Data are presented as mean ± SEM. For multiple comparisons, one-way ANOVA with post hoc Šidák if the ANOVA was significant, or Kruskal-Wallis test with post hoc Dunn’s multiple comparison if the Kruskal-Wallis test was significant and if data did not pass a normality test. A $P$ value of 0.05 or less was considered statistically significant with $*P < 0.05$, $**P < 0.01$, $***P < 0.001$, $***P < 0.0001$, and NS = not significant.
